# Single-cell analysis reveals multidimensional fidelity across human cardiac organoid models

**DOI:** 10.64898/2026.11.29.770044

**Authors:** Anna Fredericks, Katherine G Zyner, Siqu Long, Carla Lucia Wahlich, Anai Gonzalez-Cordero, Pengyi Yang

## Abstract

Human cardiac organoids (hCOs) are increasingly used to model human cardiac biology and disease, yet how faithfully different protocols reproduce the cellular properties of the human heart remains unclear. We systematically evaluated published single-cell and single-nucleus transcriptomic datasets against *in vivo* heart references to compare cellular composition, maturity, transcriptional identity, adult-heart assignment, and cardiomyocyte chamber identity across models. Cardiomyocytes were consistently represented and were among the more mature organoid-derived populations, whereas several non-cardiomyocyte populations remained substantially less mature. Cell identity varied across cell types and protocols and was largely uncoupled from maturity within individual cell types. Adult-heart-unassigned cells included fetal cardiac-compatible, extra-cardiac, and unresolved populations, while cardiomyocytes showed a recurring ventricular bias in models lacking explicit atrial patterning. Together, these findings demonstrate that hCO fidelity is multidimensional, with distinct limitations across cardiac cell populations and biological properties that should inform model selection and optimisation.

## Main

The human heart is a highly coordinated multicellular organ in which specialised cell populations interact within spatially organised niches to support cardiac structure and function ^1,2^. Disruption of this system underlies congenital heart disease, one of the most prevalent classes of congenital anomalies ^3^, and acquired cardiovascular disease, which remains the leading cause of global mortality and a major contributor to disability ^4,5^. Direct investigation of human cardiac biology is constrained by limited access to developing and diseased human heart tissue, leaving important aspects of cardiac development and disease mechanisms unresolved ^6^. Animal models have provided fundamental insights into cardiovascular biology and disease, but marked species-specific differences in cardiac electrophysiology can limit the direct translation of some findings to humans ^7^. Human pluripotent stem cell (hPSC)-derived cardiac models provide a complementary experimental system and have demonstrated utility for modelling inherited cardiac disease ^8^, predicting patient-specific cardiotoxic responses ^9^, and developing regenerative approaches to cardiac injury ^10^.

Much of the development of human stem cell-based cardiac models has centred on cardiomyocytes. Although hPSC-derived cardiomyocytes reproduce many features of human cardiac cells, their incomplete maturation and substantial cellular heterogeneity remain well-recognised limitations ^11–13^. Human cardiac organoids (hCOs) move beyond this cardiomyocyte-centred paradigm by generating multicellular tissues in which cardiomyocytes develop alongside other cardiac-associated populations. Landmark studies have demonstrated self-organising cardiac structures containing cardiomyocytes together with fibroblasts, endothelial, and other associated lineages, accompanied by increasingly complex tissue organisation and cardiac morphogenesis ^14–16^. Subsequent approaches have further enabled atrial and ventricular specification and increasingly stable chamber-like architectures ^17,18^. These advances raise an important question - whether cardiomyocyte immaturity represents the predominant maturation deficit in multicellular hCOs, or whether other cardiac populations exhibit comparable or greater degrees of immaturity.

More broadly, hCO fidelity is unlikely to represent a single property. Current models are evaluated using diverse measures of cellular composition, morphology, electrophysiology, mechanical function, and molecular state, each capturing different aspects of model performance ^19^. Single-cell studies of individual hCO systems have begun to resolve their cellular identities and composition ^15,17^, while a bulk transcriptomic comparison across several hCO systems has shown that generation approaches can differ substantially in maturity and cellular heterogeneity ^20^. However, broad comparison across hCO protocols at single-cell resolution remains limited, making it difficult to determine whether a model that performs well in one respect also performs well in others. An hCO may generate the expected cell types yet contain populations that remain transcriptionally immature, or may generate cells with appropriate broad identities that incompletely resemble their *in vivo* counterparts. Cardiomyocytes may additionally differ in atrial or ventricular chamber identity. Cells not confidently captured by an adult-heart reference may represent fetal cardiac states, potential alternative lineage identities, or unresolved transcriptional states. Systematic evaluation of these properties within a common reference framework is therefore needed to establish where current hCO models reproduce the human heart faithfully and where their principal limitations lie.

Here, we systematically compared published single-cell and single-nucleus transcriptomic datasets from diverse hCO protocols against *in vivo* heart references. We evaluated cell-type composition, cellular maturity, transcriptional identity, lineage mis-specification and cardiomyocyte chamber identity within a common analytical framework. Our analyses reveal that hCO fidelity is strongly multidimensional. Cardiomyocytes were consistently represented and were among the more mature organoid-derived populations, whereas maturation of several non-cardiomyocyte lineages remained substantially more limited. Cellular maturity and transcriptional identity further captured distinct aspects of model performance, and protocols that performed well for one cell type or property did not necessarily perform similarly for others. Together, our findings provide a cell-resolved framework for comparing the distinct strengths and limitations of hCO models, providing a basis for evaluating their suitability for different biological applications.

## Results

### Cardiac organoid models show variable cell-type coverage of the human heart

We assembled publicly available single-cell and single-nucleus transcriptomic datasets from 11 published human cardiac organoid models encompassing diverse differentiation strategies, culture formats and biological objectives (**Supplementary Table 1**). These included models generated through self-organisation, assembly of separately differentiated cell populations, or self-organisation with subsequent incorporation of additional cell types. To enable systematic comparison of their cellular composition, we established a common annotation framework (see Methods) using human heart scRNA-seq and snRNA-seq reference datasets from the adult Heart Cell Atlas (HCA)^1^. The references encompassed seven major cardiac cell populations comprising cardiomyocytes, endothelial cells, fibroblasts, mural cells, myeloid cells, mesothelial cells, and neural cells across multiple cardiac regions (**Fig. 1a and Supplementary Fig. 1a**). Harmonised reference annotations were highly consistent with the original dataset labels (**Supplementary Fig. 1b,c**) and were supported by canonical cell-type marker expression (**Supplementary Fig. 1d**).

**Figure 1.**
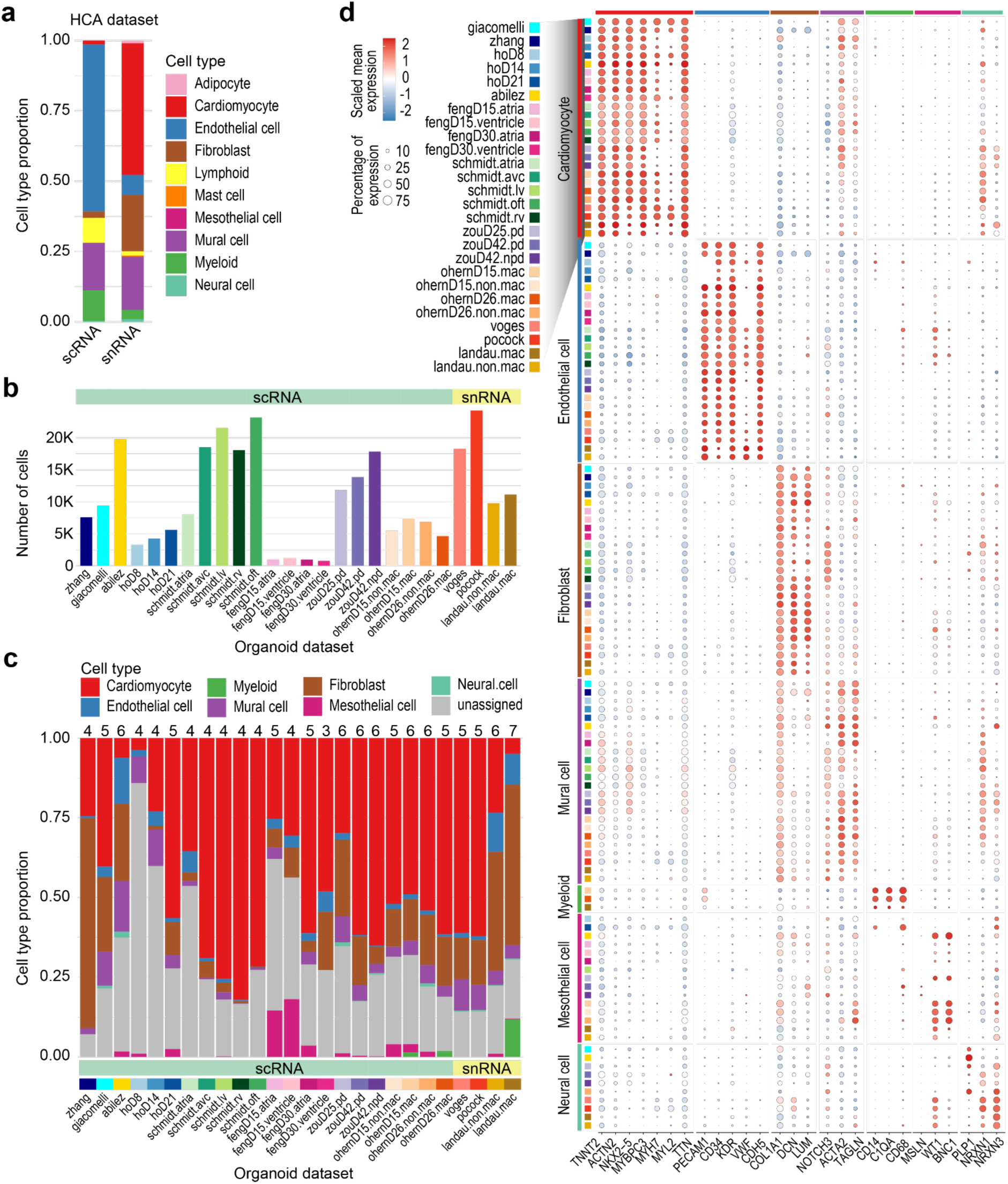
Overview and cell type annotation of human cardiac organoids using human heart reference datasets. **(a)** Cell-type composition of the human heart reference datasets profiled by single-cell RNA sequencing (scRNA-seq) and single-nucleus RNA sequencing (snRNA-seq). Bars indicate the proportion of cells assigned to each major cell type. **(b)** Number of cells included from each cardiac organoid dataset. The sequencing modality for each dataset is indicated above the plot. **(c)** Cell-type composition of individual cardiac organoid datasets following harmonised cell type annotation. Bars indicate the proportion of cells assigned to each major cell type. Cells without a confidently assigned cell type label are shown as unassigned. Numbers above each bar indicate the number of annotated cell types represented in each organoid dataset. **(d)** Expression of canonical marker genes across annotated cell types in individual cardiac organoid datasets. Rows correspond to annotated cell populations within each dataset and columns correspond to marker genes grouped by cell type. Dot size represents the percentage of cells expressing each gene and colour represents scaled mean expression of each gene.

Applying this annotation framework across the cardiac organoid datasets revealed substantial variation in cell-type coverage between models and culture stages (**Fig. 1b,c**). Individual models contained between three and seven annotated cell types, with most containing four to six. Cardiomyocytes were the most consistently represented population, whereas the presence and observed relative abundance of non-cardiomyocyte populations varied considerably across models. Endothelial cells and fibroblasts were represented across many datasets, whereas mural, mesothelial and neural populations were less consistently detected. Myeloid populations were largely restricted to the Landau and O’Hern models, both of which incorporated externally differentiated immune-cell lineages. The assigned cell identities were supported by the expected expression of canonical cell-type markers across datasets (**Fig. 1d**). Observed cell-type proportions should be interpreted cautiously, particularly for cardiomyocytes, as differences in cellular maturity and morphology between adult and organoid-derived cardiomyocytes may affect their relative recovery during tissue dissociation and single-cell profiling ^1,21^. Together, these findings demonstrate that cardiac organoid models differ substantially in their representation of the broader cardiac cellular repertoire, highlighting cell-type coverage as an important dimension of model comparison.

### Cellular maturity varies across cardiac organoid protocols and cell types

We next assessed cellular maturity across cardiac organoid models using CytoTRACE2 ^22^, for which lower potency scores indicate greater maturity. CytoTRACE2 scores varied substantially across both organoid models and cell types, with organoid-derived populations generally showing higher potency than the corresponding cell types in the adult HCA reference (**Fig. 2a**). For the scRNA-seq datasets, we additionally assessed maturity using transcriptomic entropy ^23^, which similarly assigns lower scores to more mature cells. Entropy scores showed a broadly similar pattern of variation across models and cell types to CytoTRACE2 scores (**Supplementary Fig. 2a**) and were moderately correlated with CytoTRACE2 scores across matched datasets and cell types (r = 0.44; **Fig. 2b,c**), providing complementary evidence that the two measures capture related variation in cellular maturity. Within longitudinal protocol series, such as Ho, Feng and Zou, later culture stages generally showed lower CytoTRACE2 potency scores than earlier stages, particularly for cardiomyocytes, consistent with increasing cellular maturity over culture time (**Fig. 2a**).

**Figure 2.**
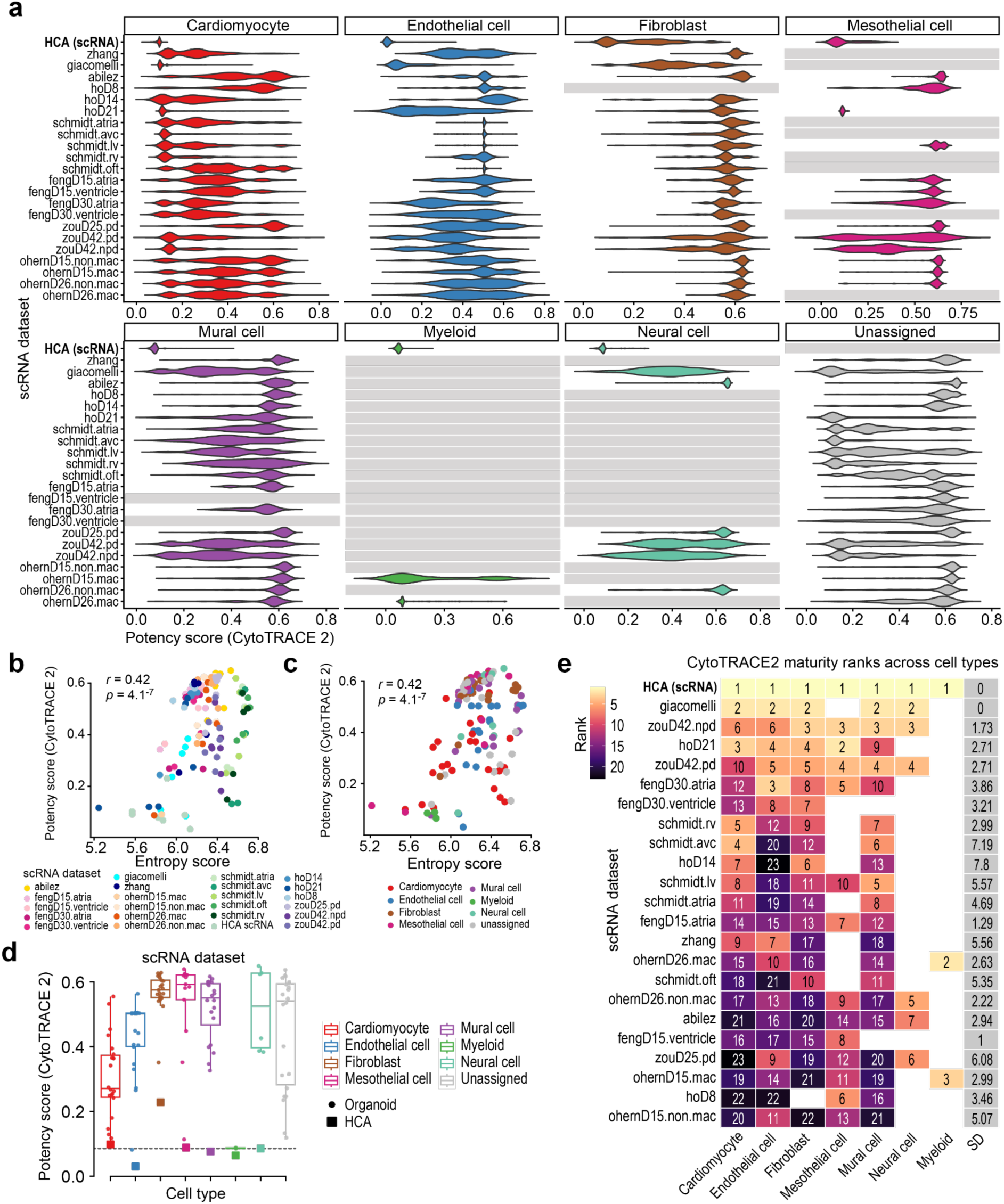
Assessment of cellular maturity across scRNA-seq cardiac organoid datasets. **(a)** Distribution of CytoTRACE2 potency scores across annotated cell types in individual scRNA-seq cardiac organoid datasets and the HCA scRNA-seq reference. Lower potency scores indicate greater cellular maturity. **(b)** Association between median CytoTRACE2 potency and entropy scores across scRNA-seq datasets. Points are coloured by dataset. Pearson correlation coefficient and associated *p*-value are shown. **(c)** Association between median CytoTRACE2 potency and entropy scores across scRNA-seq datasets. Points are coloured by annotated cell type. Pearson correlation coefficient and associated *p*-value are shown. **(d)** Comparison of CytoTRACE2 potency scores across cell types in scRNA-seq datasets. Boxplots summarise potency scores across organoid datasets for each cell type, with individual organoid datasets shown as circles and the corresponding HCA reference values shown as squares. Dashed horizontal lines indicate the median CytoTRACE2 potency score across the HCA reference cell types. **(e)** Maturity ranks of scRNA-seq datasets across annotated cell types. Datasets were ranked within each cell type according to the median CytoTRACE2 potency score, with lower scores receiving higher maturity ranks (rank 1 indicating greatest maturity). Numbers indicate ranks and SD denotes the standard deviation of ranks across cell types.

Comparison across cell types revealed marked differences in the degree of maturation achieved by current hCO protocols (**Fig. 2d**). Cardiomyocytes generally showed lower CytoTRACE2 potency scores than endothelial, fibroblast, mesothelial, mural, and neural populations across the scRNA-seq organoid datasets. Myeloid cells also showed relatively low potency scores in the O’Hern model, where separately differentiated monocyte precursors were incorporated into cardiac organoids. Their lower potency scores at day 26 compared with day 15 were consistent with further maturation during organoid culture (**Fig. 2a,d**). Importantly, the consistently low potency scores across HCA cell types suggest that the greater variation observed in organoids reflects differences in relative maturation rather than solely cell-type-specific scoring biases. Cardiomyocytes showed comparatively greater maturation than non-cardiomyocyte populations generated within current hCO models.

We next asked whether differentiation protocols that generated relatively mature cells of one type also did so for other cell types. Datasets were ranked within each cell type according to median CytoTRACE2 potency and the consistency of these ranks was compared across cell types (**Fig. 2e**). The HCA reference ranked first across all assessed populations. Among the scRNA-seq organoid datasets, the Giacomelli model showed the most consistently high relative maturity, ranking second across the cell types assessed. In contrast, most other datasets showed substantially greater variation in rank across cell types. Thus, relative maturation varied substantially across cell types, and a protocol that generated a comparatively mature population of one cell type did not necessarily generate similarly mature populations of others. CytoTRACE2 analysis of the smaller snRNA-seq collection showed a similar overall pattern, with cardiomyocytes displaying lower potency than several non-cardiomyocyte populations and the corresponding HCA populations providing a consistently low-potency baseline (**Supplementary Fig. 2b,c**). Notably, the separately differentiated macrophages incorporated into the Landau model exhibited low potency scores, comparable to those of the adult HCA reference (**Supplementary Fig. 2b**). Relative maturity rankings were more consistent across cell types in these datasets (**Supplementary Fig. 2d**). However, given the smaller number of snRNA-seq datasets and protocols, these ranking patterns should be interpreted cautiously. Together, these analyses show that maturation varies substantially across both hCO models and constituent cell types, with cardiomyocytes generally achieving greater relative maturation than several non-cardiomyocyte populations.

### Cell identity varies across cardiac organoid protocols and is distinct from cellular maturity

Having established differences in cellular maturity, we next assessed how closely organoid-derived cell populations recapitulated the transcriptional identity of their corresponding *in vivo* heart cell types. Cell identity, quantified by correlating Cepo-derived cell identity scores ^24^ between organoid cell types and their corresponding HCA reference populations (see Methods), varied substantially across protocols, cell types and culture stages in the scRNA-seq datasets (**Fig. 3a**). Summarising these scores across models further highlighted differences among cell types (**Fig. 3b**), with cardiomyocytes generally showing greater transcriptional similarity to their corresponding *in vivo* population than several non-cardiomyocyte populations, particularly mesothelial, mural, and neural cells. Myeloid cells also showed relatively high identity scores in the O’Hern model, which incorporated externally differentiated myeloid precursors. Similar variation across cell types was observed in the smaller snRNA-seq collection (**Fig. 3b** and **Supplementary Fig. 3a**).

**Figure 3.**
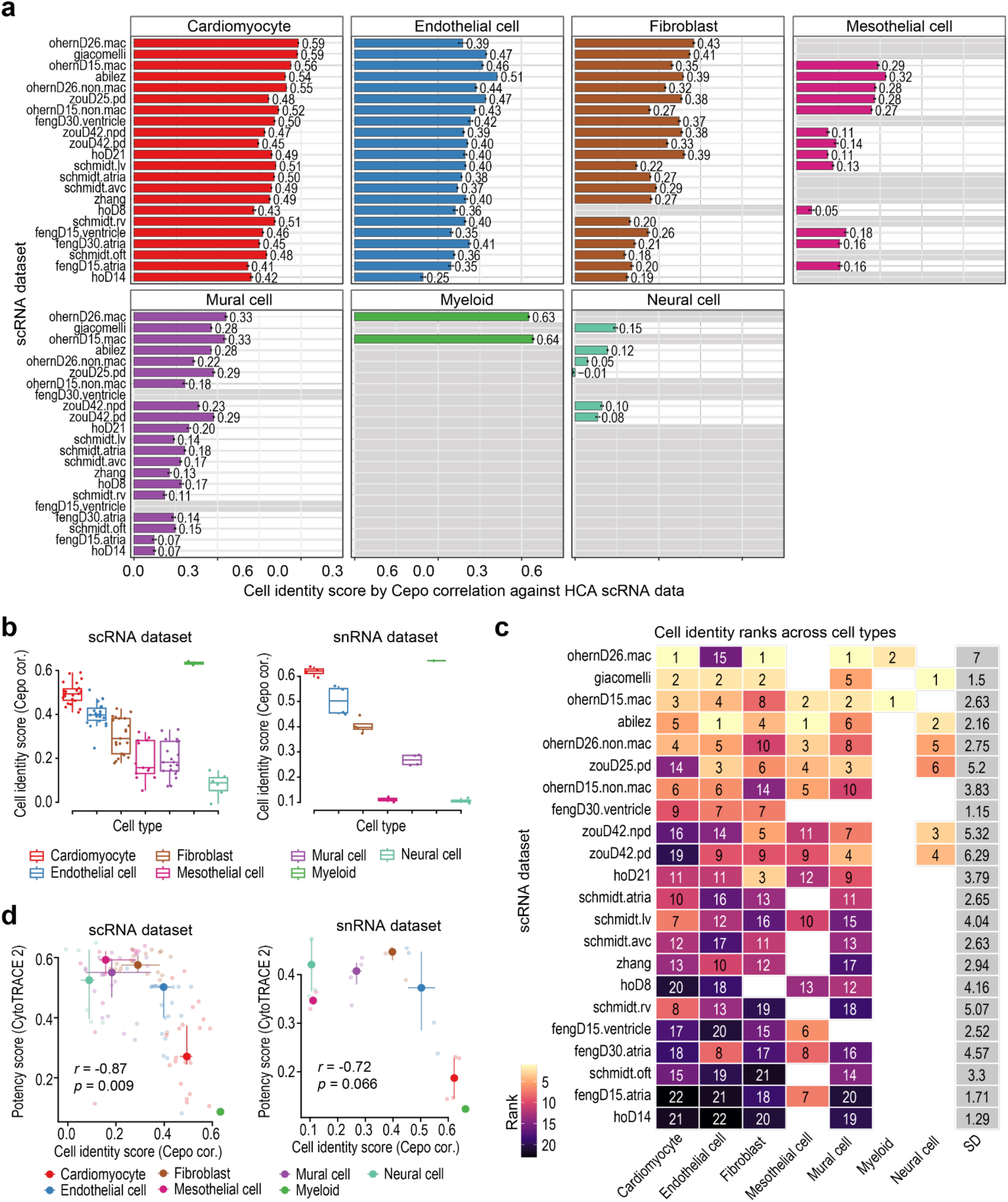
Assessment of cell identity across cardiac organoid datasets and its relationship with cellular maturity. **(a)** Cell identity across annotated cell types in individual scRNA-seq cardiac organoid datasets. Cell identity was quantified by Cepo correlation against the corresponding cell type in the HCA scRNA-seq reference, with higher scores indicating greater transcriptional similarity to the *in vivo* reference. **(b)** Comparison of cell identity across cell types in scRNA-seq and snRNA-seq cardiac organoid datasets, respectively. Boxplots summarise the distribution of Cepo correlation scores across organoid datasets for each cell type, with individual datasets shown as points. **(c)** Cell identity ranks of scRNA-seq cardiac organoid datasets across annotated cell types. Datasets were ranked within each cell type according to their Cepo correlation scores, with lower ranks indicating greater cell identity, with rank 1 indicating greatest transcriptional similarity. Numbers indicate ranks, and SD denotes the standard deviation of ranks across cell types. **(d)** Association between cell identity and cellular maturity across cell types in scRNA-seq and snRNA-seq cardiac organoid datasets. Each point represents an annotated cell type and shows its median Cepo correlation and median CytoTRACE2 potency score across datasets. Points are coloured by cell type. Pearson correlation coefficients and associated *p*-values are shown. Lower CytoTRACE2 potency scores indicate greater cellular maturity.

We next compared overall cell identity of individual hCO models across cell types by ranking datasets within each cell type according to their Cepo correlation scores (**Fig. 3c**). Rankings varied considerably across cell types, such that models showing greater transcriptional similarity for one population did not necessarily show similarly high transcriptional similarity for others. For example, the Abilez model ranked first for endothelial and mesothelial identity but fifth for cardiomyocytes and sixth for mural cells, illustrating differences in relative transcriptional identity across cell types within the same model (**Fig. 3c**). Variation in rankings across cell types was also observed in the snRNA-seq datasets (**Supplementary Fig. 3b**). Thus, cell identity varied substantially according to the cell type being considered and could not be adequately represented by a single protocol-level ranking.

We then examined the relationship between cell identity and cellular maturity. When cell types were considered together, median cell identity scores were strongly negatively correlated with median CytoTRACE2 potency scores across the scRNA-seq datasets (r = −0.87, p = 0.009; **Fig. 3d**). Because lower CytoTRACE2 scores indicate greater maturity, cell types with greater transcriptional similarity to their in vivo counterparts also tended to be more mature. A similar negative trend was observed across cell types in the snRNA-seq datasets (r = −0.72, p = 0.066; **Fig. 3d**), although the smaller number of cell populations provided more limited statistical support for this association. Importantly, this relationship largely disappeared when hCO models were compared within individual cell types. Across the scRNA-seq datasets, little or no association between cell identity and maturity was observed for cardiomyocytes (r = −0.05), fibroblasts (r = −0.17) or mural cells (r = −0.07), while endothelial cells showed a moderate negative trend (r = −0.39) and mesothelial cells a positive trend (r = 0.52); but none of these within-cell-type associations reached statistical significance (**Supplementary Fig. 3c**). The strong pooled relationship therefore appears to arise predominantly from differences between cell types rather than from a consistent association between identity and maturity across protocols within the same cell type.

Together, these results show that cell identity and cellular maturity capture different yet complementary dimensions of hCO fidelity, and that greater maturity within a given cell type does not necessarily imply greater transcriptional similarity to its in vivo counterpart.

### Adult-heart-unassigned cells include fetal cardiac-compatible and extra-cardiac states

The preceding analyses evaluated hCO composition, cellular maturity, and cell identity using a common adult-heart HCA reference. We next asked what biological identities were represented among cells that could not be confidently assigned within this adult-heart reference space. Adult-heart-unassigned cells were first assessed against a fetal heart reference ^25^ and classified as fetal cardiac-compatible when they showed confident correspondence to fetal cardiac states, using the same mapping criteria as for adult HCA (see Methods). Cells remaining unassigned were then evaluated against reference datasets from other human tissues and designated extra-cardiac assigned when a high-confidence tissue identity was obtained, while cells that remained unclassified were retained as unresolved (**Fig. 4a**).

**Figure 4.**
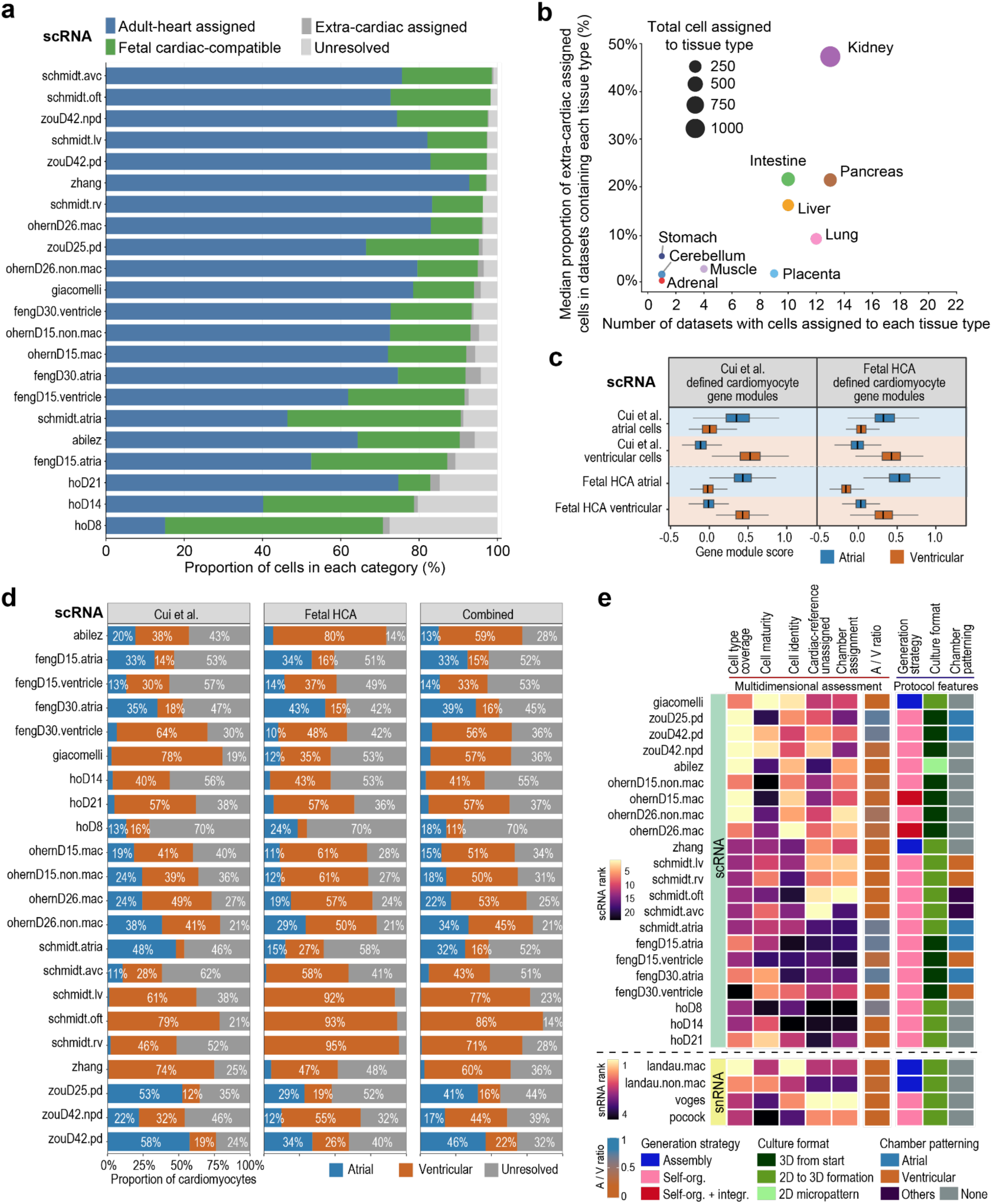
Adult-heart-unassigned cell states and cardiomyocyte chamber identity across cardiac organoid models. **(a)** Proportions of cells in scRNA-seq cardiac organoid datasets classified as adult-heart assigned, fetal cardiac-compatible, extra-cardiac assigned, or unresolved following sequential reference mapping. **(b)** Prevalence and relative abundance of predicted extra-cardiac tissue identities across scRNA-seq datasets. The x-axis indicates the number of datasets containing cells assigned to each tissue identity, and the y-axis indicates the median proportion of extra-cardiac assigned cells attributable to that identity among datasets in which it was detected. Point size represents the total number of cells assigned to each tissue identity across datasets. **(c)** Atrial and ventricular cardiomyocyte gene-module scores in Cui et al. and fetal HCA reference atrial and ventricular cardiomyocytes. Gene-module scores were calculated using cardiomyocyte gene modules defined from the Cui et al. dataset or the fetal HCA reference. Boxplots show the distribution of module scores for atrial and ventricular gene modules. **(d)** Proportions of cardiomyocytes in individual scRNA-seq cardiac organoid datasets assigned as atrial, ventricular, or unresolved using gene modules defined from the Cui et al. dataset, the fetal HCA reference, or the combined classification approach. Percentages are shown within bars where space permits. **(e)** Relative ranks of scRNA-seq and snRNA-seq cardiac organoid datasets across five dimensions, including cell type coverage, cellular maturity, cell identity, cells unassigned to cardiac references and cardiomyocyte chamber assignment. Datasets were ranked separately within each sequencing modality for each dimension, with lower ranks indicating more favourable values for the corresponding metric. Chamber assignment represents the proportion of cardiomyocytes classified as atrial or ventricular, whereas A/V ratio describes their relative atrial-ventricular representation. Annotation columns indicate selected protocol features, including generation strategy, culture format, and chamber patterning. Chamber patterning indicates the intended chamber or regional specification of each protocol.

Across most scRNA-seq hCO datasets, the majority of cells were assigned directly to adult-heart populations, whereas the proportions of fetal cardiac-compatible, extra-cardiac, and unresolved cells varied substantially between models (**Fig. 4a**). In several datasets, fetal cardiac-compatible cells accounted for a substantial fraction of the populations not captured by the adult-heart reference, indicating that failure to resemble an adult-heart state does not necessarily imply lineage mis-specification. Longitudinal datasets also showed a general increase in adult-heart-assigned cells and a reduction in fetal cardiac-compatible cells at later culture stages, including the Ho D8–D21, Zou PD D25–D42, and Feng atrial and ventricular D15–D30 series (**Fig. 4a**). These changes are consistent with a shift towards more adult-like cardiac transcriptional states over culture time. A similar pattern of adult-heart-assigned, fetal cardiac-compatible, and unresolved populations was observed across the smaller snRNA-seq collection (**Supplementary Fig. 4a**).

We next characterised the identities of the extra-cardiac assigned cells. Predicted tissue identities included kidney, pancreas, lung, intestine, liver, placenta, muscle, adrenal, cerebellum, and stomach, with both their prevalence and relative abundance varying substantially across datasets (**Fig. 4b** and **Supplementary Fig. 4b,c**). Kidney- and pancreas-associated identities were each detected in 13 of 22 scRNA-seq datasets, while lung, intestine, liver, and placenta-associated identities also recurred across multiple models. Kidney-associated cells made the largest median contribution to the extra-cardiac population when present, whereas several other identities occurred less frequently or represented only small fractions of extra-cardiac assigned cells. These findings highlight the importance of distinguishing fetal cardiac-compatible states from potential extra-cardiac identities when evaluating hCO fidelity.

### Cardiomyocyte chamber identity varies across cardiac organoid models

We next investigated whether cardiomyocytes generated by different hCO protocols exhibited transcriptionally identifiable atrial or ventricular chamber identities. To assess chamber identity independently of the broad cell type annotations used above, we derived atrial and ventricular cardiomyocyte gene modules (**Supplementary Table 2**) from two reference datasets, the Cui et al. ^26^ cardiac dataset and the fetal HCA reference ^25^. In both references, atrial and ventricular gene-module scores were enriched in their corresponding cardiomyocyte populations (**Fig. 4c**). Furthermore, gene modules derived from either reference distinguished atrial and ventricular cardiomyocytes in the other reference, supporting their use for chamber identity assessment across datasets. Comparable separation was also observed in the snRNA-seq fetal HCA reference using independently derived gene modules (**Supplementary Fig. 4d**).

Applying these signatures to the scRNA-seq hCO datasets revealed substantial variation in cardiomyocyte chamber identity across models (**Fig. 4d**). The overall patterns were broadly consistent between the two reference-derived classifications, although the proportion of cardiomyocytes receiving a confident chamber assignment differed between them. In protocols designed to generate chamber-specific cardiac tissues, the inferred identities generally reflected the intended specification. For example, Feng atrial organoid models contained a greater proportion of atrial than ventricular cardiomyocytes at both D15 and D30, whereas the corresponding ventricular organoids showed predominantly ventricular representation. Chamber identity was more clearly resolved at D30 than D15, with a greater proportion of cardiomyocytes assigned to the intended identity and fewer unresolved cells, particularly in the ventricular organoids. Similarly, Schmidt models directed towards ventricular cardiac regions showed predominantly ventricular assignments.

Changes in chamber assignment were also observed across culture stages in other longitudinal datasets. In the Ho series, most cardiomyocytes remained unresolved at D8, whereas ventricular assignments increased at D14 and D21, accompanied by a reduction in unresolved cells (**Fig. 4d**). Analysis of the smaller snRNA-seq collection similarly showed substantial variation across models, with the Landau model containing both assigned and unresolved cardiomyocytes, whereas Pocock and Voges showed predominantly ventricular identities (**Supplementary Fig. 4e**). These findings reveal differences in the acquisition and resolution of atrial and ventricular transcriptional identities across hCO models and culture stages.

To place chamber identity in the context of other model properties, we compared datasets across cell type coverage, cellular maturity, cell identity, cells unassigned to cardiac references, and cardiomyocyte chamber identity, alongside key protocol features (**Fig. 4e**). No individual dataset consistently ranked highly across all dimensions, and neither generation strategy nor culture format showed an obvious association with uniformly higher scores across the assessed properties. In contrast, chamber-directed differentiation generally showed the intended atrial-ventricular composition of cardiomyocytes, as illustrated by the Feng, Schmidt and Zou models. In particular, the PD173074-treated Zou organoid datasets (Zou PD D25-D42) showed a shift towards atrial identity, consistent with the intended effect of FGFR inhibition on chamber specification ^27^. Most protocols without explicit atrial patterning also exhibited ventricular-biased A/V ratios. Moreover, the Schmidt atrioventricular canal model showed limited atrial or ventricular chamber identity, consistent with its intended specification towards a specialised cardiac region distinct from conventional atrial and ventricular myocardium. Together, these findings show that agreement between inferred cardiomyocyte chamber identity and protocol intent depends on the cardiac region being modelled and does not necessarily predict performance across other dimensions of hCO fidelity.

## Discussion

Human cardiac organoid models have become increasingly complex, yet our analyses show that their resemblance to the human heart cannot be adequately captured by a single quality metric. Instead, hCO fidelity varied across cell types and biological properties.

Cardiomyocytes were consistently represented across models and showed comparatively greater maturation and transcriptional similarity to their *in vivo* counterparts than several non-cardiomyocyte populations. Cell identity and maturity also captured distinct properties, with their strong association across cell types largely disappearing when different protocols were compared within the same cell type. Broader cell type coverage likewise did not necessarily coincide with greater maturity or transcriptional similarity of the constituent populations, indicating that cellular complexity and cellular fidelity represent distinct aspects of hCO performance. Cells not captured by the adult-heart reference included fetal cardiac-compatible, extra-cardiac, and unresolved populations, while cardiomyocytes additionally differed in atrial and ventricular chamber identity. These findings underscore the need to evaluate hCO models across multiple cellular properties, with consideration of the specific biological questions they are intended to address.

An important implication of these findings concerns how maturation is considered in multicellular cardiac models. Much of the development and evaluation of hPSC-derived cardiac systems has focused on the well-recognised immaturity and heterogeneity of cardiomyocytes ^11–13^. However, hCOs contain multiple cardiac populations that may mature to different extents. Across the datasets analysed here, cardiomyocytes were among the more mature organoid-derived populations relative to their *in vivo* counterparts, whereas endothelial, fibroblast, mesothelial and mural populations generally showed greater immaturity. This disparity is particularly relevant to models developed to investigate multicellular cardiac interactions, where the presence of supporting cardiac populations does not necessarily indicate that they have acquired mature transcriptional states. Notably, the Giacomelli model showed consistently high relative maturity across the five cardiac populations assessed, whereas other models exhibited greater variation between cell types. These findings broaden the maturation problem in hCOs beyond cardiomyocytes and suggest that maturation across multiple cardiac lineages should be considered when optimising multicellular cardiac models. Longitudinal datasets also showed changes in selected properties at later culture stages, including greater relative cellular maturity, adult-heart assignment and, in some models, more clearly resolved chamber identity, although these changes were not uniform across datasets or properties. This suggests that extending culture alone may not resolve every limitation of an hCO model. Whether incomplete maturation of individual non-cardiomyocyte populations affects tissue-level organisation, electrophysiology or function will require direct experimental testing.

Cardiomyocyte chamber identity represents another dimension of variation across hCO models. Most models without explicit atrial patterning showed predominantly ventricular identity, whereas atrial-directed protocols showed a shift towards atrial identity and ventricular-directed protocols showed the expected ventricular bias. This pattern is consistent with previous developmental studies demonstrating an important role for retinoic acid signalling in cardiac anteroposterior patterning ^28^. In human iPSC differentiation, cardiomyocytes generated without directed retinoic acid signalling are predominantly ventricular-like, whereas stage-specific activation of retinoic acid signalling promotes atrial identity ^29^. Our analysis extends these observations across independently developed hCO systems, showing that ventricular-biased cardiomyocyte identity recurs across most models lacking explicit atrial specification despite differences in differentiation strategies and cellular composition. Chamber identity nevertheless needs to be interpreted in the context of protocol intent. Models targeting specialised cardiac regions, such as the atrioventricular canal, are not expected to map directly onto an atrial-ventricular classification, and a low chamber-identity ranking in such models should therefore not be interpreted as evidence of poor model fidelity. More broadly, these findings highlight the importance of evaluating specialised cardiac identities in relation to the developmental region or biological state that a model is intended to reproduce.

The choice of *in vivo* reference is an important consideration in interpreting these comparisons. We used the adult HCA as a fixed reference for the analysis of maturity and cell identity because it provides a common endpoint across protocols generated using different differentiation strategies and collected at different culture times. Matching each model to a nominally corresponding fetal stage would instead introduce a moving reference, as culture duration does not necessarily correspond to an equivalent developmental state across protocols. Fetal heart references were therefore used for distinct questions, firstly to determine whether cells not captured by the adult-heart reference remained compatible with fetal cardiac states and secondly to support assessment of atrial and ventricular cardiomyocyte identity. This sequential reference mapping showed that failure to resemble the adult heart does not necessarily indicate lineage mis-specification. A substantial fraction of adult-heart-unassigned cells remained compatible with fetal cardiac populations, whereas a smaller fraction showed recurrent extra-cardiac identities. The recurrence of particular tissue-associated states across independently generated datasets suggests that some extra-cardiac transcriptional states may arise reproducibly across hCO differentiation protocols, although these reference-based assignments should not be interpreted as definitive tissue identities. Importantly, fetal cardiac compatibility should likewise not be taken to indicate that these cells represent persistent or developmentally arrested populations. More broadly, similarity to the adult-heart reference should be interpreted in the context of the developmental state each model is intended to represent. The adult-heart reference therefore provides a common molecular endpoint for cross-model comparison, while its biological relevance may differ according to the developmental objective of individual hCO models.

### Limitations

Several limitations should be considered when interpreting these findings. The datasets analysed in this study were generated across different laboratories, cell lines, differentiation protocols, culture durations, dissociation procedures, and sequencing platforms. Applying common references and analytical procedures help standardise comparisons, technical differences remain between studies. Furthermore, each dataset represents a particular culture stage and experimental implementation. Therefore, the relative rankings should not be interpreted as fixed properties of the differentiation protocols.

Cell-type proportions also require particular caution. Adult cardiomyocytes are large and less efficiently captured by conventional scRNA-seq ^1^. Organoid-derived cardiomyocytes are generally less mature than adult cardiomyocytes and may differ in physical properties that influence their relative recovery during dissociation and single-cell profiling ^12^. Consequently, differences in observed cell proportions between hCO and *in vivo* datasets cannot be assumed to reflect differences in tissue composition alone, and our compositional analyses emphasised cell-type presence and coverage rather than quantitative matching of relative abundance.

Our analyses also focus primarily on transcriptomic properties and therefore provide transcriptomic estimates of cellular maturity rather than direct measures of phenotypic maturation. They do not directly assess three-dimensional organisation, electrophysiological or mechanical function, responses to pharmacological perturbation, or additional molecular layers such as epigenomic, proteomic, and metabolic states. Dissociated single-cell measurements further provide limited information on spatial organisation, cell-cell interactions, and local microenvironments. The comparison is also necessarily restricted to hCO protocols for which suitable single-cell or single-nucleus transcriptomic data were publicly available. Nevertheless, cell-resolved transcriptomic analysis enables quantitative comparison of molecular maturity, cell identity, and specialised transcriptional programs that may not be readily resolved by morphological or functional measurements alone. Integration of spatial, functional, and multi-omic measurements will therefore be important for extending the dimensions of hCO fidelity considered here.

## Conclusion

Our comparative analysis demonstrates that hCO fidelity varies across cell types and biological properties, with no individual dataset consistently performing highly across all assessed dimensions. Selection of an hCO model should therefore be guided by the particular cellular features required for the intended application, while optimisation should target the specific populations or properties that remain deficient rather than assuming that improvement in one dimension will translate to others. As additional hCO protocols and increasingly comprehensive human heart references become available, systematic evaluation across complementary dimensions should provide a basis for defining where individual models most faithfully reproduce human cardiac biology and where further improvement is needed.

## Methods

### Dataset collection and processing

Cardiac organoid datasets (**Supplementary Table 1**) were selected according to predefined inclusion criteria. In particular, studies were required to use human cells, model non-diseased cardiac tissue, generate multicellular cardiac organoids containing cell populations in addition to cardiomyocytes, provide processed scRNA-seq or snRNA-seq count data, and have been published before 8 July 2026. Processed gene-by-cell count matrices were retrieved from the NCBI Gene Expression Omnibus (GEO). Where multiple batches or samples were available for an eligible dataset, all available data were included.

Downloaded datasets were processed and analysed in R v4.5.2. A uniform quality control procedure was applied across datasets. Cells or nuclei were retained if they showed non-zero expression for at least 2% of the genes detected within the corresponding dataset. For scRNA-seq datasets, cells were additionally required to have no more than 20% of their total counts derived from mitochondrial genes. For snRNA-seq datasets, the corresponding mitochondrial threshold was 5%. Following quality control, count matrices were processed using Seurat (v5.6.0) ^30^. Gene expression counts were normalised using the *NormalizeData* function. For each cell or nucleus, counts were divided by the total counts for that cell or nucleus, multiplied by 10,000, and natural log-transformed after addition of a pseudocount of 1. The *FindVariableFeatures*, *ScaleData* and *RunPCA* functions were subsequently applied using default parameters. For datasets comprising multiple batches, UMAP embeddings were generated using the first 50 principal components and inspected for evidence of strong batch-associated separation.

### Cell type annotation

HCA reference data (version 1) were downloaded from the Heart Cell Atlas website (https://www.heartcellatlas.org) ^1^. Raw count matrices, log-normalised expression matrices and associated metadata were assembled as Seurat objects and separated into scRNA-seq and snRNA-seq reference datasets. Multiome data from HCA version 2 were excluded. Cells were filtered according to the quality-control criteria described in the original HCA study ^1^, and cell types represented by only a single cell or nucleus were removed. *FindVariableFeatures*, *ScaleData*, and *RunPCA* were then applied separately to the scRNA-seq and snRNA-seq references using default parameters. UMAP embeddings were generated from the first 30 principal components using *RunUMAP*.

To obtain harmonised reference cell-type labels, scReClassify (v1.16.0) ^31^ was applied separately to the scRNA-seq and snRNA-seq HCA references. scReClassify performs post-hoc assessment and refinement of existing cell-type annotations using semi-supervised learning. The resulting scReClassify annotations were used as the final cell type labels for the reference datasets. A common annotation strategy was then applied to all cardiac organoid datasets. Organoids profiled by scRNA-seq were annotated against the HCA scRNA-seq reference, whereas organoids profiled by snRNA-seq were annotated against the corresponding HCA snRNA-seq reference. Three independent annotation methods were used, namely scClassify (v1.22.0) ^32^, Seurat (v5.6.0) ^30^ label transfer, and SingleR (v2.12.0)^33^. Specifically, scClassify was trained on the scRNA-seq or snRNA-seq HCA reference using balanced cell type counts and then applied to organoid datasets generated using the corresponding sequencing modality. For Seurat label transfer, *FindTransferAnchors* and *TransferData* were used to identify shared features between the reference and organoid datasets and assign cell type labels. SingleR was applied using Wilcoxon rank-sum tests. Default parameters were used for all annotation methods unless otherwise specified. A cell was then assigned a cell type label when at least two of the three methods produced the same annotation. Cells for which fewer than two methods agreed were designated unassigned. This consensus strategy was used to increase the robustness of cell type assignments across datasets.

Following consensus annotation, cell types represented by fewer than 20 cells or nuclei within an individual organoid dataset were reassigned as unassigned. Cells assigned a lymphoid identity were also reassigned as unassigned because these predictions showed low annotation confidence and lymphoid lineages were not expected to arise from the cardiac organoid differentiation protocols included in this study.

### Cell maturity analysis

Cell maturity was assessed using CytoTRACE2 ^22^ and Shannon entropy ^23^. For CytoTRACE2, raw count matrices were combined separately for the scRNA-seq and snRNA-seq datasets. Within each sequencing modality, genes were restricted to those shared across all included datasets. CytoTRACE2 was then applied to the combined count matrix to generate a potency score ranging from 0 to 1 for each cell or nucleus, with higher scores indicating greater developmental potential and therefore lower cellular maturity. Transcriptomic entropy was calculated for scRNA-seq datasets using functions provided by the authors in their GitHub repository (https://github.com/skannan4/cm-entropy-score). Scores were calculated separately for each dataset-cell-type combination. For each cell, ribosomal protein genes were excluded, and the 1,000 most highly expressed genes were retained. Shannon entropy was calculated from the relative expression of these genes, with higher scores indicating greater transcriptional diversity and lower cellular maturity.

### Cell identity analysis

Cell identity was assessed by comparing cell type-specific gene identity profiles between cardiac organoid datasets and the corresponding HCA reference using Cepo (v1.16.0) ^24^, which quantifies cell identity gene expression across cell populations. scRNA-seq and snRNA-seq datasets were analysed separately. Normalised expression values were used as input to Cepo. Within each sequencing modality, genes were retained if they showed non-zero expression in more than 5% of cells or nuclei in at least one cell type within a dataset and were shared across the datasets included in the comparison.

For the HCA reference, Cepo statistics were calculated separately for each combination of batch, cardiac region, and donor. The resulting Cepo statistics were then averaged across these strata for each cell type. For each organoid dataset, 10 rounds of stratified random subsampling without replacement were performed. In each round, 80% of cells from each annotated cell type were sampled and Cepo statistics were calculated for the resulting subsample, with the minimum cell number required by Cepo set to 15. Repeated subsampling was used to assess the sensitivity of cell identity estimates to cell selection. For each cell type, Pearson correlation coefficients were calculated between the Cepo statistics from each organoid subsample and those of the corresponding cell type in the HCA reference using pairwise complete observations. Cell identity for each dataset and cell type was summarised as the median Pearson correlation across the 10 subsampling replicates, with higher correlations indicating greater transcriptional similarity to the corresponding *in vivo* cell type. Error bars represent the median correlation ± one standard deviation of the replicate correlations.

### Identification of fetal cardiac-compatible and extra-cardiac states

Cells from the organoid datasets that remained unassigned by the adult HCA reference were further classified against the fetal HCA reference corresponding to each sequencing modality ^25^, with the scRNA-seq reference used for scRNA-seq organoid datasets and the snRNA-seq reference used for snRNA-seq organoid datasets. Fetal HCA reference data were downloaded from the Heart Cell Atlas website (https://www.heartcellatlas.org/). Log-normalised expression matrices and associated metadata were assembled as a Seurat object and separated into scRNA-seq and snRNA-seq fetal reference datasets. Cells were filtered according to the quality-control criteria described in the original fetal HCA study. *FindVariableFeatures*, *ScaleData*, and *RunPCA* were then applied separately to the scRNA-seq and snRNA-seq references using default parameters. UMAP embeddings were generated from the first 30 principal components using *RunUMAP*. The same consensus annotation approach described above was applied to assign fetal cell type labels to unassigned cells following adult HCA reference mapping. The original mid-grain fetal-heart annotations were used as reference labels, and an assignment was accepted when at least two of the three annotation methods produced the same label. Cells meeting this criterion were designated fetal cardiac-compatible, whereas the remaining cells were provisionally classified as unresolved. For the scRNA-seq organoid datasets, unresolved cells were subsequently mapped to the human fetal multi-organ reference ^34^ using Azimuth (v0.5.1) to identify potential extra-cardiac states across multiple fetal tissues. Cells assigned to a non-cardiac tissue with an organ prediction score of at least 0.7 were designated extra-cardiac. Cells that did not meet these criteria remained unresolved.

### Cardiomyocyte chamber identity analysis

Atrial and ventricular cardiomyocyte gene modules were defined independently using the Cui et al. reference ^26^ and the fetal HCA reference corresponding to each sequencing modality^25^. The raw count matrices and associated metadata for the Cui et al. reference were assembled as Seurat objects. Cells were retained according to the filtering described in the original study and RNA counts were log-normalised using Seurat’s *NormalizeData* function with default parameters. The fetal HCA reference was processed as described previously. Atrial and ventricular cardiomyocytes were identified using the annotations provided with each *in vivo* reference. Differential expression between atrial and ventricular cardiomyocytes was performed using Seurat’s *FindMarkers* function with a Wilcoxon rank-sum test. Genes with an FDR-adjusted P-value below 0.05 and an average log2 fold change greater than 0.5 were included in the atrial module, whereas genes with an average log2 fold change below - 0.5 were included in the ventricular module. For each sequencing modality, modules were restricted to genes available across the corresponding reference and organoid datasets. Module scores were calculated from log-normalised RNA expression using Seurat’s *AddModuleScore* function.

For each reference-derived atrial and ventricular module pair, a cardiomyocyte was classified as atrial when its atrial module score was positive and exceeded its ventricular module score by more than 0.1. A cardiomyocyte was classified as ventricular when its ventricular module score was positive and exceeded its atrial module score by more than 0.1. Cardiomyocytes meeting neither criterion were designated unresolved. For scRNA-seq organoid datasets, classifications were performed separately using the Cui et al. and fetal HCA-derived modules. The combined results for atrial, ventricular, and unresolved proportions were calculated as the arithmetic mean of the corresponding proportions obtained from the two classifications. For snRNA-seq organoid datasets, classification was based on the fetal HCA snRNA-seq-derived modules. Category proportions were calculated relative to all cardiomyocytes within each dataset.

## Data availability

Previously published datasets re-analysed in this study are available from the Gene Expression Omnibus (GEO) and include Giacomelli ^35^ (GSE147694), Zhang ^36^ (GSE166462), Ho ^37^ (GSE168464), Abilez ^38^ (GSE185194), Feng ^39^ (GSE163619), Schmidt ^40^ (GSE239890), Zou ^27^ (GSE269572 & GSE284348), O’Hern ^41^ (GSE280807), Pocock & Voges ^42,43^ (GSE287136), Landau ^44^ (GSE263650), and Cui ^26^ (GSE106118). Source data are provided with this paper.

## Code availability

All code used to perform the analyses is publicly available and hosted on GitHub at https://github.com/PYangLab/cardiacOrganoids.

## Acknowledgements

This study was supported by R. T. Hall Trust to A.G.C. and P.Y.; P.Y. was supported by an ARC Future Fellowship (FT250100252). K.G.Z. was supported by a Children’s Medical Research Institute Postdoctoral Fellowship. A.F. and C.L.W. were supported by University of Sydney Tuition Fee Scholarships and The Children’s Medical Research Institute scholarships. ChatGPT (OpenAI) was used during manuscript preparation to assist with language editing, organisation, and refinement of the presentation of the manuscript. All AI-assisted text and suggestions were critically reviewed, verified and edited by the authors, who take full responsibility for the scientific content and conclusions of the manuscript.

## Author contributions

P.Y. and A.G.C. conceptualised the study. P.Y. and A.F. designed the computational analysis strategy. A.F. curated the datasets and performed the computational analyses, with input from S.L. and C.L.W. S.L. designed the analytical approach for Figure 4. K.G.Z. led the biological interpretation of the results. A.F. and P.Y. wrote the initial draft of the manuscript, with contributions from K.G.Z. P.Y., A.G.C. and K.G.Z. supervised the study. P.Y. and A.G.C. acquired funding. All authors reviewed, edited and approved the final manuscript.

## Competing interests

None declared.

## Notes

https://github.com/PYangLab/cardiacOrganoids

### Competing Interest Statement

The authors have declared no competing interest.

