## Supplemental figures for "Single-cell analysis reveals multidimensional fidelity across human cardiac organoid models"

### Supplementary Figures

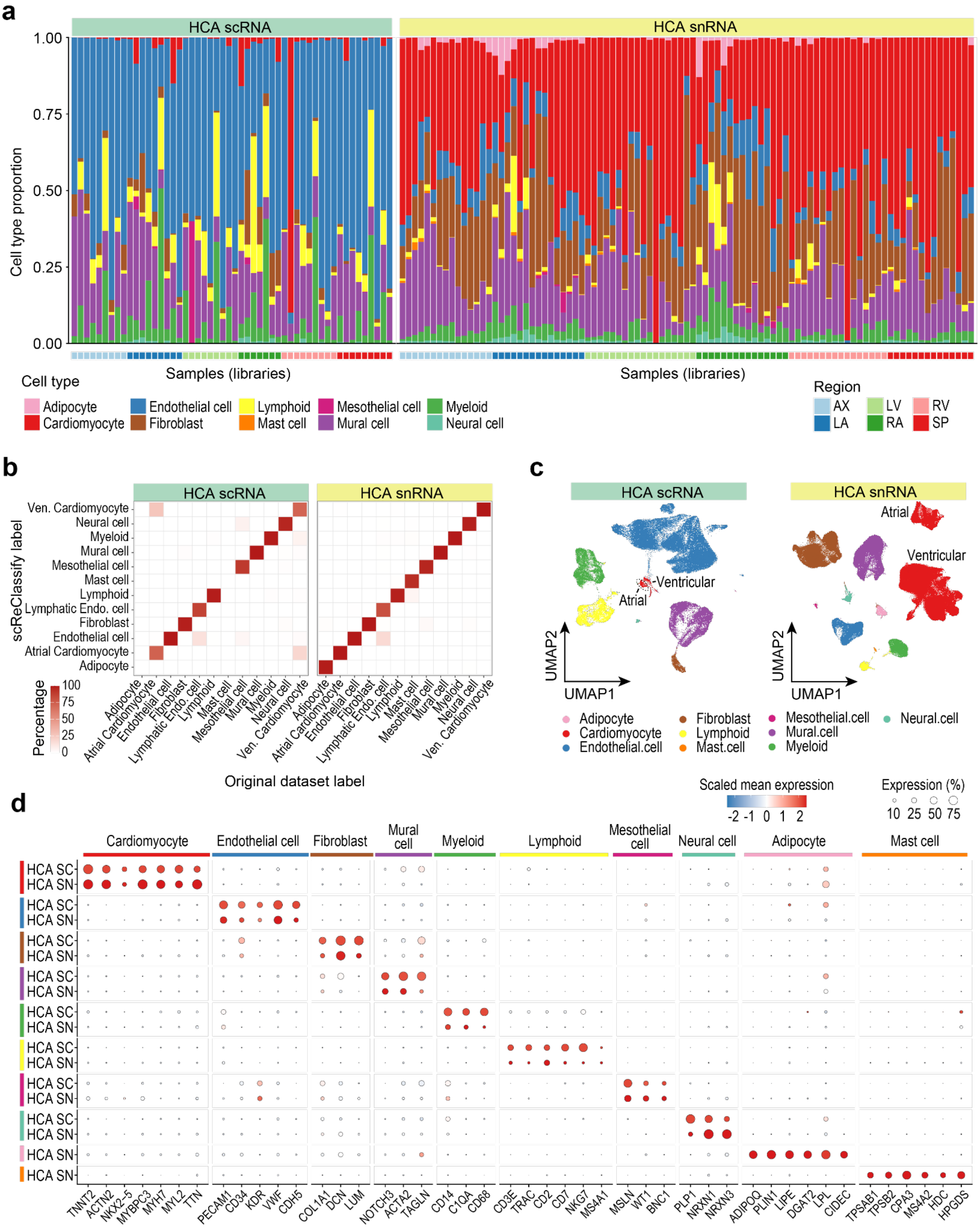


**Supplementary Figure 1. Cell type annotation of the human heart reference datasets.**

**(a)** Cell type composition across individual samples/libraries in the HCA scRNA-seq and snRNA-seq datasets. Bars indicate, from the original study, the proportion of cells assigned to each major cell type and cardiac region is indicated below each plot.

**(b)** Comparison between original dataset cell type labels and scReClassify labels for the HCA scRNA-seq and snRNA-seq datasets. Colour intensity indicates the percentage of cells assigned to each label combination.

**(c)** UMAP representation of cells from the HCA scRNA-seq and snRNA-seq datasets coloured by annotated cell type. Atrial and ventricular cardiomyocyte populations are indicated.

**(d)** Expression of canonical marker genes across annotated cell types in the HCA scRNA-seq (HCA SC) and snRNA-seq (HCA SN) datasets. Dot size represents the percentage of cells expressing each gene and colour represents scaled mean expression.

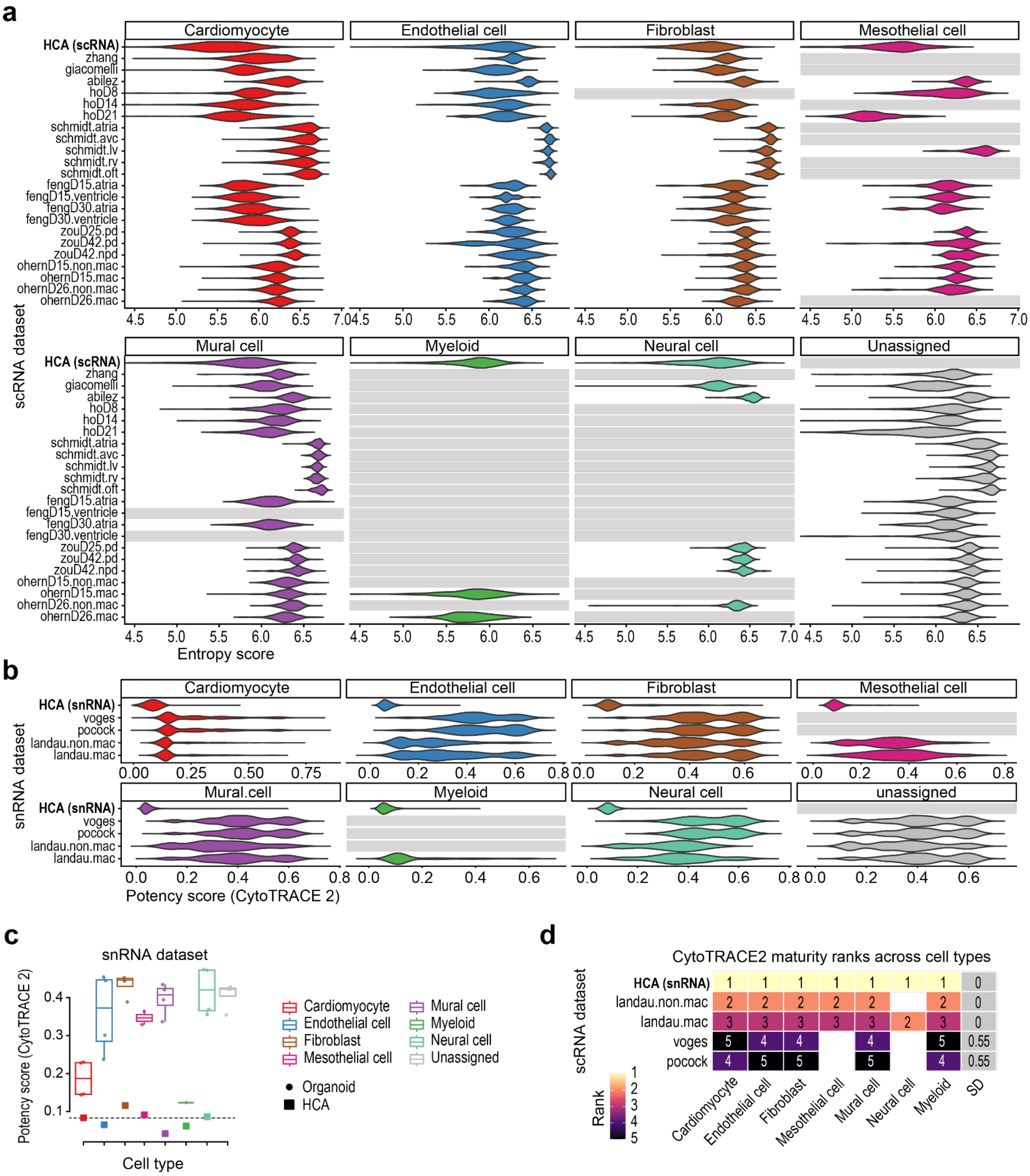

**Supplementary Figure 2. Cellular maturity assessment using entropy and CytoTRACE2.**

**(a)** Distribution of entropy scores across annotated cell types in individual scRNA-seq cardiac organoid datasets and the HCA scRNA-seq reference. Lower entropy scores indicate greater cellular maturity.

**(b)** Distribution of CytoTRACE2 potency scores across annotated cell types in individual snRNA-seq cardiac organoid datasets and the HCA snRNA-seq reference.

**(c)** Comparison of CytoTRACE2 potency scores across cell types in snRNA-seq datasets. Boxplots summarise potency scores across organoid datasets for each cell type, with individual organoid datasets shown as circles and the corresponding HCA reference values shown as squares. Dashed horizontal lines indicate the median CytoTRACE2 potency score across HCA reference.

**(d)** Maturity ranks of snRNA-seq datasets across annotated cell types. Datasets were ranked within each cell type according to the median CytoTRACE2 potency score, with lower ranks indicating greater maturity. SD denotes the standard deviation of ranks across cell types.

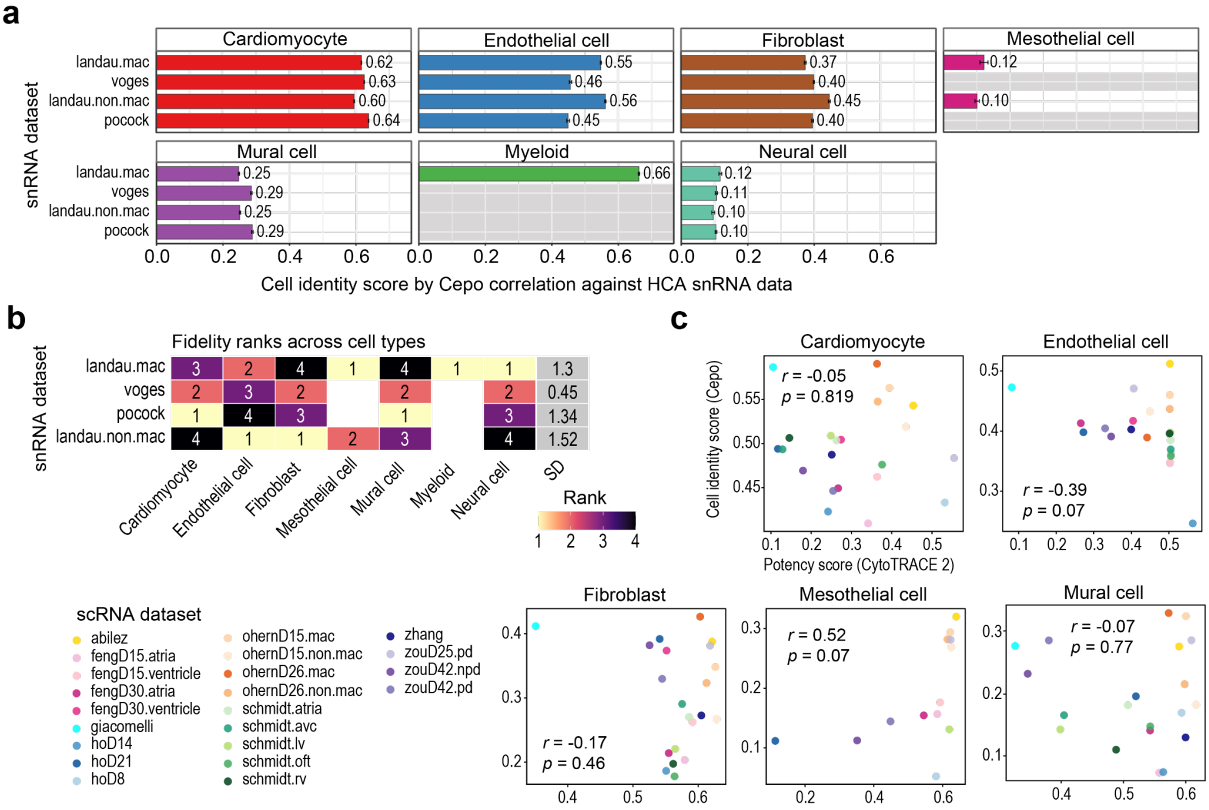


**Supplementary Figure 3. Cell identity across snRNA-seq cardiac organoid datasets and its relationship with cellular maturity.**

**(a)** Cell identity across annotated cell types in individual snRNA-seq cardiac organoid datasets. Cell identity was quantified by Cepo correlation against the corresponding cell type in the HCA snRNA-seq reference, with higher scores indicating greater transcriptional similarity to the in vivo reference.

**(b)** Cell identity ranks of snRNA-seq cardiac organoid datasets across annotated cell types. Datasets were ranked within each cell type according to their Cepo correlation scores, with lower ranks indicating greater cell identity. Numbers indicate ranks, and SD denotes the standard deviation of ranks across cell types.

**(c)** Association between cell identity and cellular maturity across individual cell types in the scRNA-seq cardiac organoid datasets. Each point represents an organoid dataset and is coloured by dataset. Cell identity was quantified using Cepo correlation and cellular maturity using CytoTRACE2 potency scores. Pearson correlation coefficients and associated *p*-values are shown for each cell type. Lower CytoTRACE2 potency scores indicate greater cellular maturity.

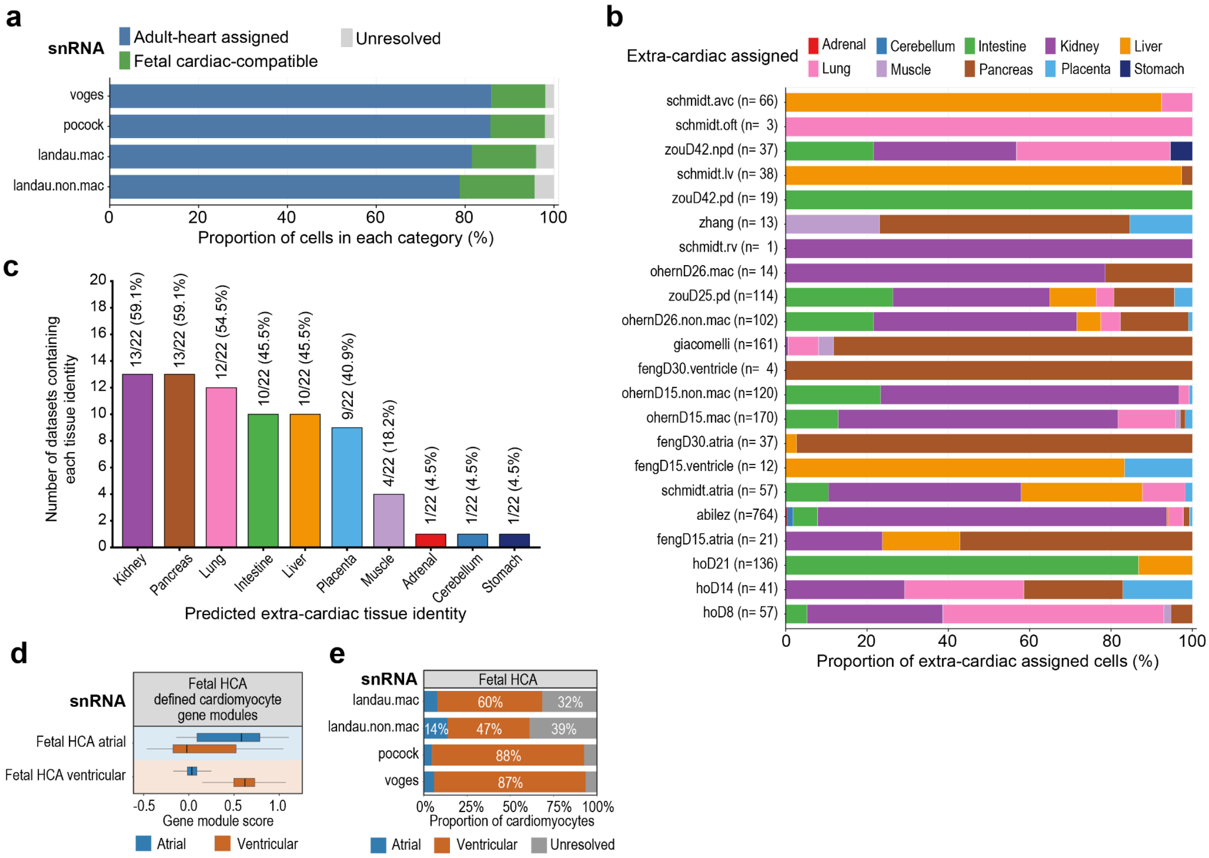


**Supplementary Figure 4. Extra-cardiac tissue identities and cardiomyocyte chamber identity across cardiac organoid datasets.**

**(a)** Proportions of cells in snRNA-seq cardiac organoid datasets classified as adult-heart assigned, fetal cardiac-compatible, or unresolved following sequential reference mapping.

**(b)** Predicted tissue identities of extra-cardiac assigned cells in individual scRNA-seq cardiac organoid datasets. Bars show the proportion of extra-cardiac assigned cells attributed to each predicted tissue identity and sum to 100% within each dataset. The number of extra-cardiac assigned cells in each dataset is shown in parentheses.

**(c)** Number of scRNA-seq datasets containing cells assigned to each predicted extra-cardiac tissue identity. Labels above bars indicate the number and percentage of the 22 scRNA-seq datasets in which each identity was detected.

**(d)** Atrial and ventricular cardiomyocyte gene module scores in fetal HCA atrial and ventricular cardiomyocytes for the snRNA-seq reference. Gene module scores were calculated using snRNA-seq fetal HCA-defined cardiomyocyte gene modules.

**(e)** Proportions of cardiomyocytes in individual snRNA-seq cardiac organoid datasets assigned as atrial, ventricular, or unresolved using snRNA-seq fetal HCA-defined cardiomyocyte gene modules. Percentages are shown within bars where space permits.
